# Genomic insertion sites of the Scl-Cre^ERT^ and Mx1-Cre transgenes disrupt mitochondrial gene expression

**DOI:** 10.64898/2026.12.04.771498

**Authors:** James W. Swann, Edna M. Stewart, Oakley C. Olson, Brandon D. Wright, Melissa A. Proven, Aaron D. Viny, Emmanuelle Passegué

## Abstract

Mouse Cre-LoxP systems are used widely to test gene functions, including the transgenic Scl-Cre^ERT^ and Mx1-Cre lines that target hematopoietic stem and progenitor cells (HSPC). However, the genomic locations and structures of many transgenes remain incompletely defined, complicating breeding strategies and obscuring potential insertion-associated effects. Here, we combined short and long read whole genome sequencing to resolve insertion sites and structures of the well-established Scl-Cre^ERT^ and Mx1-Cre transgenes. We find that the Scl-Cre^ERT^ transgene is integrated into chromosome 4, ∼5kb upstream of the gene *Echdc2*, causing deletion of native genomic sequence and forming a complex insertion containing multiple transgene copies together with an unexpected 28.5kb fragment of bacterial DNA derived from *Streptococcus oralis*. This insertion is associated with marked overexpression of *Echdc2* in hematopoietic cells. We further show that the Mx1-Cre transgene is inserted within an intron of the gene *Micu1* on chromosome 10, where it causes local intron retention and reduced expression of the mitochondrial calcium transporter *Micu1*. Collectively, these findings resolve the genomic structures of two widely used hematopoietic Cre lines, uncover previously unrecognized insertion-associated genetic alterations, and provide practical tools and important context for future studies using these models.

**Key Points:**

- The Scl-Cre^ERT^ transgene is inserted on chromosome 4, driving marked overexpression of the gene *Echdc2*.
- The Mx1-Cre transgene is located in an intron of the *Micu1* gene on chromosome 10, resulting in intron retention and decreased *Micu1* expression.

## Introduction

Cre-LoxP systems are powerful tools for mouse genetics that permit inactivation of target genes to evaluate their functions^1^. In blood cells, several Cre lines target different levels of the hematopoietic hierarchy, with Fgd5-Cre^2^ and Tie2-Cre^3^ expressed in quiescent subsets of hematopoietic stem cells (HSC), Scl-Cre^ERT[4]^ and Hoxb5-Cre^ERT[5]^ in most HSCs, and Vav1-iCre^6^ and Mx1-Cre^7^ in all hematopoietic cells as well as some bone marrow (BM) stromal cells. Whereas modern Cre lines are created using CRISPR/Cas9 targeting of specific loci, earlier lines were generated by injection of cloned transgene constructs into zygotic pronuclei. Although older transgenic Cre lines are often effective recombinases, a major disadvantage is that transgenes can insert at any location in the genome, potentially affecting gene expression or causing complex rearrangement events^8^. Unknown transgene insertion sites can also complicate breeding strategies because genetic linkage between transgenes and target alleles on the same chromosome can prevent recovery of desired genotypes. Pinpointing insertion sites has been challenged by the limitations of short read whole genome sequencing (WGS) to characterize large, complex transgene integrations. However, advances in sequencing technology, particularly long read WGS, offer new opportunities for transgene characterization because single reads of 10,000 base pairs (bp) can span transgene sequences and their genomic flanking regions^9^. Here, we combined short and long read WGS to identify the insertion sites of the hematopoietic Scl-Cre^ERT^ and Mx1-Cre lines, uncovering complex insertion structures, previously unrecognized genomic alterations, and dysregulation of nearby genes.

## Methods

### Short read whole genome sequencing

Short read (i.e. 300 bp) WGS data were downloaded from the National Center for Biotechnology Information (NCBI) BioProject PRJNA909339^[10]^. Fastq files were aligned to the mouse mm10 genome using *minibwa*^11^, and structural variants were predicted with *DELLY*^12^.

### Long read whole genome sequencing

Genomic DNA from murine lineage^-^/Sca-1^+^/c-Kit^+^ (LSK) cells was sheared to an average fragment size of 10-15 kbp, prepared using Oxford Nanopore Technologies (ONT) Ligation Sequencing Kit version (v)14, and sequenced using the ONT PromethION Solo 2 platform. Files were base called with *Dorado* (v5.2.0) then aligned to the mouse mm10 genome using *minimap2*^[13]^.

### Evaluation of *Echdc2* and *Micu1* activity

Expression of candidate genes was evaluated by qRT-PCR and protein levels were quantified using Western blots using purified BM cells. Metabolic activity was evaluated using Seahorse assays (Agilent) and mitochondrial calcium levels were assessed by Rhod-2 AM staining.

Detailed methods are described in the Supplemental Information.

## Results

### Scl-Cre^ERT^ transgene is inserted on chromosome 4

The Scl-Cre^ERT^ transgene utilizes an enhancer region from the 3’ end of the *Tal1* (i.e., *Scl*) gene to drive specific expression in HSCs^13^. This enhancer was cloned downstream of the *Tal1* promoter and a Cre^ERT^ sequence^4^. Using published short read WGS data from *Scl-Cre^ERT+/-^*mice^10^, we confirmed marked overrepresentation of the corresponding regions of *Tal1* (**Figure 1A**). We used these regions to construct an estimated sequence for the transgene, which also incorporated a generic Cre^ERT^ sequence along with 2 sequences produced by *de novo* assembly from junction regions (**Figure 1B**). We added this putative transgene sequence as a new contig in the mm10 reference while also masking both endogenous *Tal1* regions and the *Esr1* gene that shares sequence homology with parts of the Cre^ERT^ sequence (**Supplemental Figure 1A**). Next, we aligned WGS files to this reference and used *DELLY*^12^ to search for structural variants involving the transgene. Results of this analysis showed a projected link to the autosomal *Tal1* gene, which was probably driven by the similarity of the transgene to the endogenous sequence, as well as two proposed insertion sites on chromosome (Chr)4 and Chr1 (**Figure 1C**). To identify the exact site and sequence of the transgene, we performed long read WGS in *Scl-Cre^ERT+/-^* mice using the ONT platform. We did not identify single reads spanning the entire insertion, but progressive assembly of reads confirmed that the transgene was located at Chr4:108,159,324, causing deletion of ∼1,200 bp at this site, which is ∼5,000 bp upstream of the protein-coding gene *Echdc2* (**Figure 1D**). At the 5’ flank of the insertion, we observed fragments of Cre, *Tal1* enhancer, and cloning vectors, followed by a sequence of ∼28,500 bp that mapped to the genome of the bacterium *Streptococcus oralis*. Alignment of short read WGS to the *S. oralis* genome confirmed the presence of this sequence in independently generated data (**Supplemental Figure 1B**), excluding the possibility of contamination of long read WGS samples. *S. oralis* is a common oral commensal of humans^15^, suggesting that bacterial DNA was incorporated into the transgene construct during cloning. Although the fragment of *S. oralis* DNA contained multiple genes, we did not detect their expression upon analysis of bulk RNA sequencing (RNA-seq) samples from *Scl-Cre^ERT+/-^* mice, suggesting the bacterial genes cannot be transcribed in this context. Following the bacterial sequence, we observed the intended transgene structure, consisting of promoter-Cre^ERT^-enhancer. However, copy number estimation using *CNVPytor*^16^ suggested there were ∼4 copies of this sequence (**Figure 1E**), and single reads showed that some copies were aligned 5’ to 3’, whereas others were 3’ to 5’. Finally, at the 3’ flank, we observed a fragment of ∼1,700 bp derived from Chr1, which explained the insertion patterns predicted by short read WGS analysis. Using these data, we designed primers for genotyping the wild type and mutant alleles at Chr4, which will now distinguish mice that possess one or two copies of the transgene (**Supplemental Figure 1C**). Collectively, these data pinpoint the genomic location of the Scl-Cre^ERT^ construct and uncover unforeseen complexity in the structure of the inserted transgene, including incorporation of a large bacterial DNA fragment. Moreover, they show how combined analysis of short and novel long read WGS data can resolve complex genetic rearrangements.

**Figure 1.**
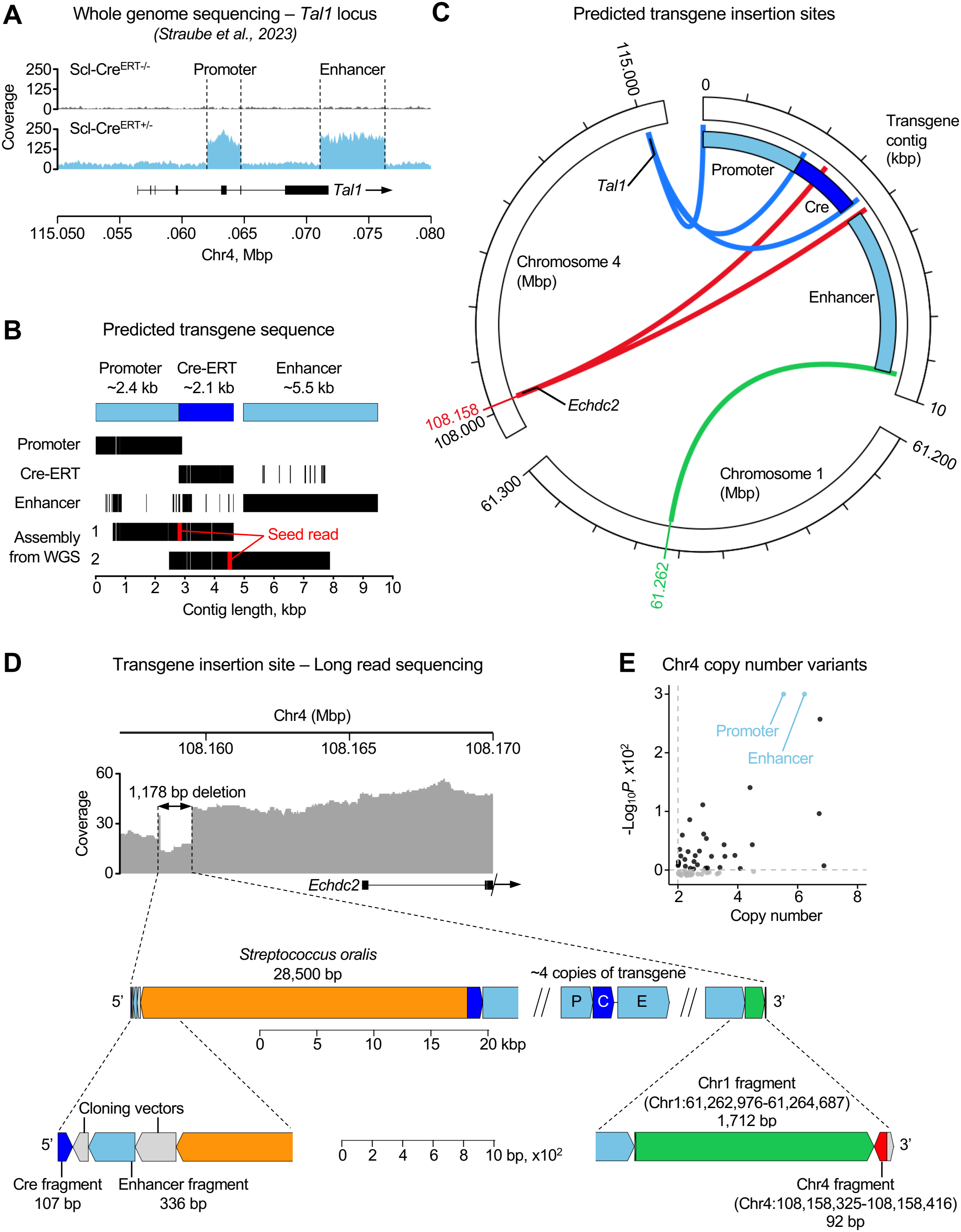
The Scl-Cre^ERT^ transgene is inserted in chromosome 4. **A,** Coverage for short read whole genome sequencing at *Tal1* locus, located on chromosome (Chr)4. Mbp: million base pairs. **B,** Schematic showing assembly of sequence blocks to produce an estimated consensus sequence for the Scl-Cre^ERT^ transgene contig. kbp: kilobase pairs, WGS: whole genome sequencing. **C,** Circle plot showing predicted structural variants involving the transgene contig (top right) and either Chr4 (top left) or Chr1 (bottom). **D,** Insertion site and structure of the Scl-Cre^ERT^ transgene on Chr4. **E,** Copy number variants for Chr4, showing *Tal1* promoter and enhancer regions of the transgene. *P. values* from Gaussian distribution fit.

### The Scl-Cre^ERT^ transgene causes overexpression of *Echdc2*

The Scl-Cre^ERT^ transgene inserted close to the gene *Echdc2* encoding the mitochondrial enzyme enoyl-coenzyme hydratase domain containing 2. Analysis of single-cell RNA sequencing (scRNA-seq) data of hematopoietic stem and progenitor (HSPC)-enriched lineage^-^/Sca-1^+^/c-Kit^+^ (LSK) or lineage^-^/c-Kit^+^ (LK) BM cells from 3 different model systems^17^ utilizing the Scl-Cre^ERT^ driver showed markedly increased expression of *Echdc2* in all cases (**Figure 2A**). In fact, *Echdc2* was rarely detected in HSPCs in *Scl-Cre^ERT-/-^* controls but was observed in 30-60% of cells in *Scl-Cre^ERT+/-^* mice, suggesting that the transgene directly drives *Echdc2* overexpression. Most *Echdc2* reads mapped to the 3’ terminus of the gene (**Figure 2B**) as expected for RNA-seq samples prepared with poly-(A) selection, with no reads showing ectopic portions of the transgene and thus confirming that overexpression was not driven by transgene fusion with the *Echdc2* gene. We also validated *Echdc2* overexpression in independently generated bulk RNA-seq samples (**Supplemental Figure 1D**) as well as by qRT-PCR (**Figure 2C**). At the protein level, ECHDC2 was again undetectable in control mice but greatly increased in *Scl-Cre^ERT+/-^* littermates (**Figure 2D**), demonstrating that *Echdc2* overexpression resulted in protein accumulation. To understand the basis for *Echdc2* overexpression, we analyzed single-cell ATAC-seq data from LSK cells, finding increased accessibility of the locus in *Scl-Cre^ERT+/-^* cells (**Supplemental Figure 1E**). This suggests that the transgene maintains accessibility of chromatin at its insertion site, thus also enhancing *Echdc2* expression. In other tissues, the enzyme ECHDC2 regulates mitochondrial activity, aerobic glycolysis, and glucose uptake^18^. However, we found that *Echdc2* overexpression did not affect mitochondrial membrane potential (**Figure 2E**) or metabolic activity in flux assays in BM LK cells (**Figure 2F**). Collectively, these data demonstrate robust *Echdc2* overexpression driven by insertion of the Scl-Cre^ERT^ transgene. However, these changes had little functional impact, suggesting a limited role for *Echdc2* in HSPC metabolism under steady state conditions.

**Figure 2.**
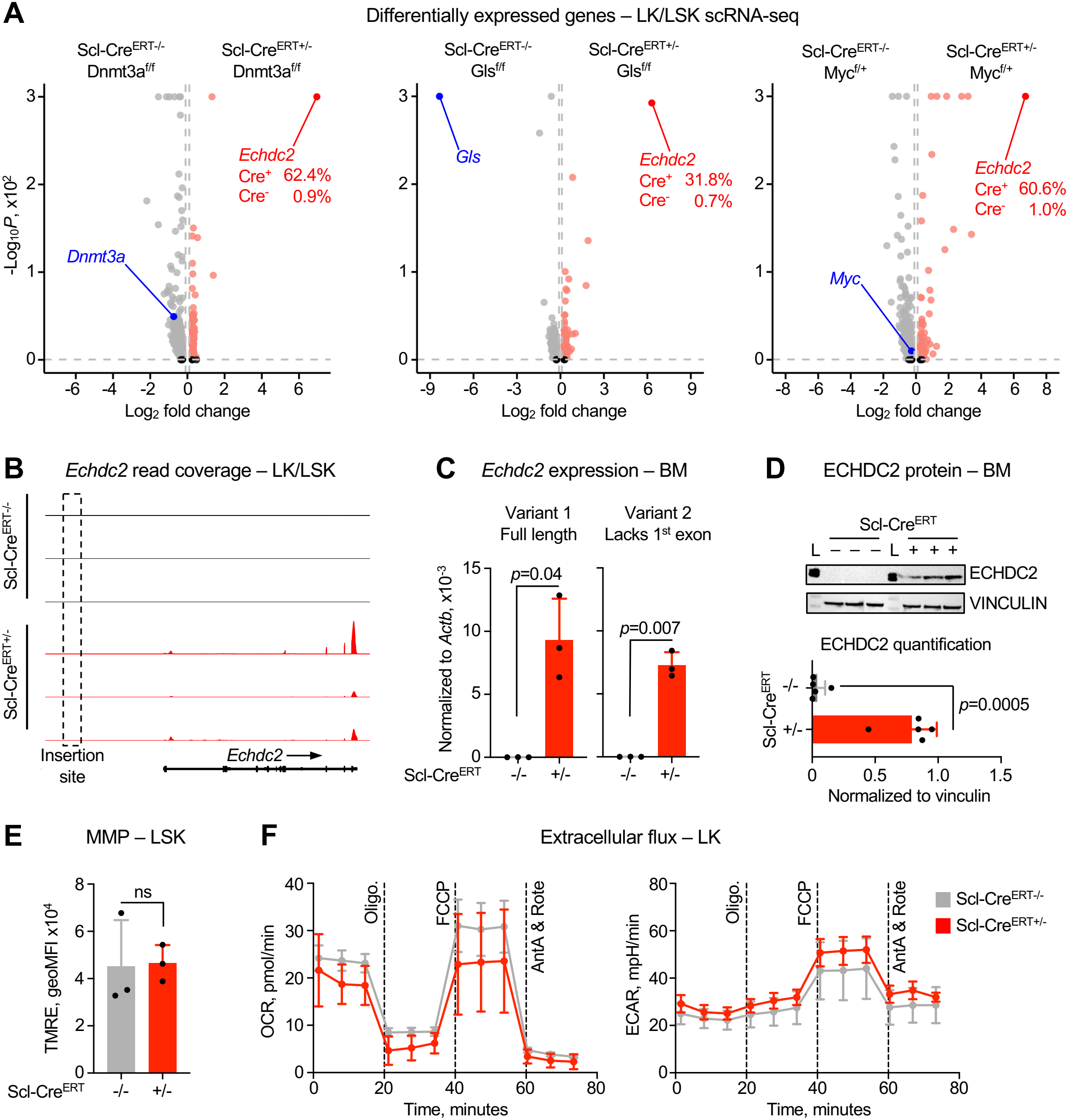
Scl-CreERT transgene causes Echdc2 overexpression. **A,** Volcano plots showing differentially expressed genes in single-cell RNA sequencing (scRNA-seq) comparing *Scl-Cre^ERT-/-^* to *Scl-Cre^ERT+/-^* mice across indicated models. LK: lineage^-^/c-Kit^+^ cells, LSK: lineage^-^ /Sca-1^+^/c-Kit^+^ cells. *P. values* from Wilcoxon rank-sum tests. **B,** Coverage of RNA reads from scRNA-seq in *Scl-Cre^ERT-/-^* and *Scl-Cre^ERT+/-^* mice. **C,** Expression of *Echdc2* in bone marrow (BM) by qRT-PCR. **D,** Quantification of ECHDC2 protein in BM samples by Western blot. **E,** Measurement of mitochondrial membrane potential (MMP) in LSK cells using tetramethylrhodamine, ethyl ester, perchlorate (TMRE) staining by flow cytometry. **F,** Evaluation of oxygen consumption rate (OCR) and extracellular acidification rate (ECAR) using Seahorse assays in BM LK cells. Points represent mean ±S.D. for n=3 mice per group, *P. values* from two-way ANOVA. Oligo.: oligomycin A, FCCP: carbonylcyanide-4-trifluoromethoxyphenylhydrazone, AntA & Rote.: antimycin A and rotenone. For C, D, and E, points represent individual mice with mean ±S.D. *P. values* from Welch’s t test.

### The Mx1-Cre transgene is inserted in an intron of the *Micu1* gene

The Mx1-Cre line exploits the sensitivity of the *Mx1* gene promoter to type I interferons (IFN); it consists of the *Mx1* promoter, a Cre sequence, and a section of the human growth hormone (*GH1*) gene^7^. Upon exposure to IFNs, activation of the *Mx1* promoter drives Cre expression in all hematopoietic cells as well as leptin receptor (LepR)-expressing mesenchymal stromal cells (MSC) in the BM niche^19,20^. We followed the same approach to characterize the insertion of the transgene by first identifying sections of *Mx1* and *GH1* genes used in the construct (**Figure 3A and Supplemental Figure 2A**) before producing an estimated sequence for short read WGS alignment (**Figure 3B**). Structural variant analysis predicted a single insertion site away from the endogenous *Mx1* gene, which was in an intron between exons 4 and 5 of the gene *Micu1* (**Figure 3C**). We confirmed this finding by long read WGS, with the insertion at Chr10:59,747,198 and a deletion of ∼2,500 bp of endogenous sequence (**Figure 3D**). The 5’ genomic flank led directly into the expected transgene structure that actually contained the entire human *GH1* gene, with ∼4 copies arranged 5’ to 3’ (**Figure 3E**), following by a small fragment of cloning vector at the 3’ flank. We then used this sequence information to design primers that distinguished wild type and mutant alleles (**Supplemental Figure 2B**). Together, these data precisely define the genomic location and structure of the Mx1-Cre transgene, revealing its insertion within an intron of *Micu1*, and the presence of multiple tandem repeats of the transgene.

**Figure 3.**
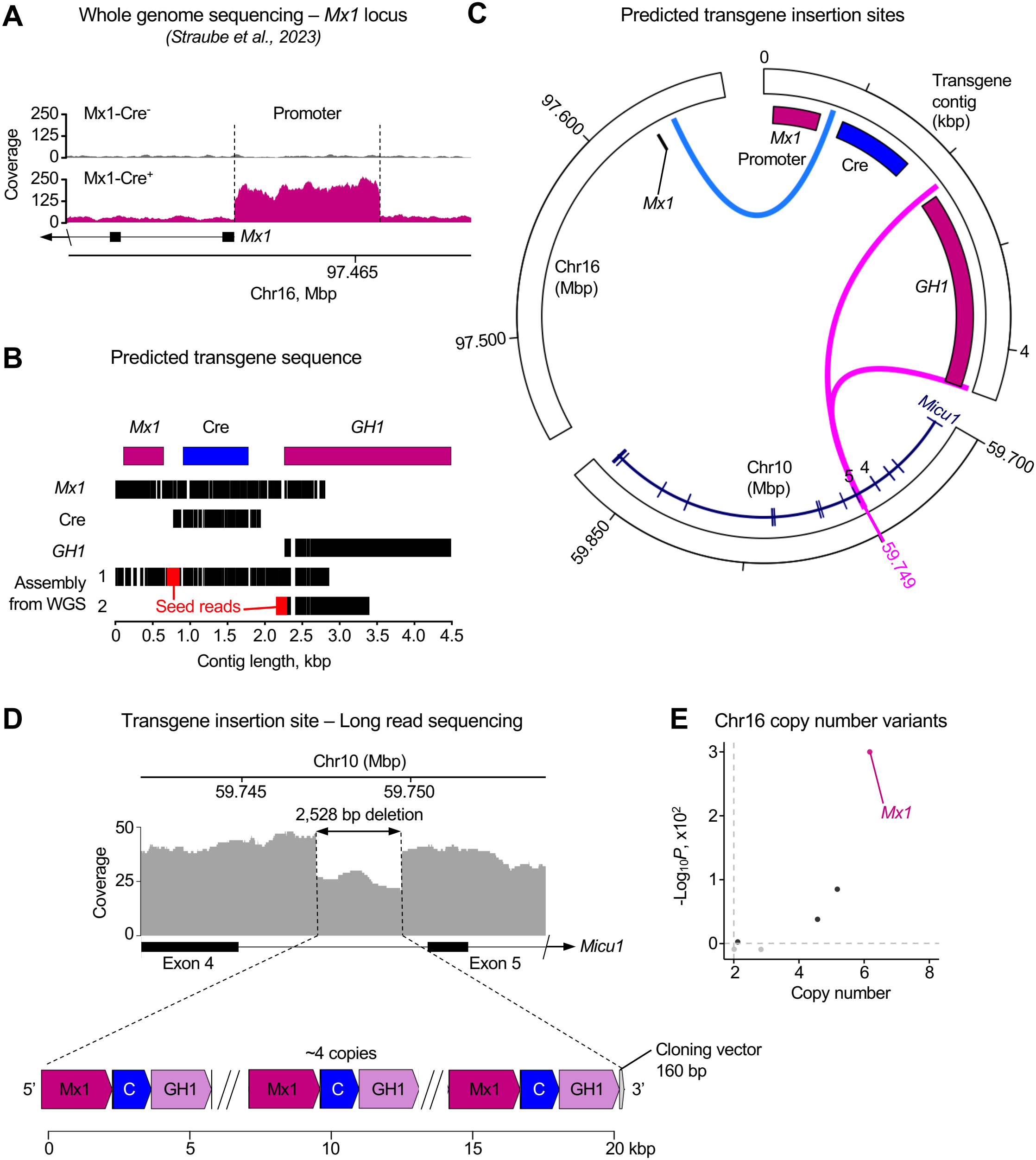
The Mx1-Cre transgene is inserted in chromosome 10. **A,** Coverage for short read whole genome sequencing at *Mx1* locus, located on chromosome Chr10. **B,** Schematic showing assembly of sequence blocks to produce an estimated consensus sequence for the Mx1-Cre^ERT^ transgene contig. **C,** Circle plot showing predicted structural variants involving the transgene contig (top right) and either Chr16 (top left) or Chr10 (bottom). Selected exons of *Micu1* gene are indicated. **D,** Insertion site and structure of the Mx1-Cre transgene on Chr10. **E,** Copy number variants for Chr16, showing *Mx1* promoter region of the transgene. *P. values* from Gaussian distribution fit.

### The Mx1-Cre transgene disrupts splicing and expression of *Micu1*

The gene *Micu1* encodes mitochondrial calcium uptake 1 that regulates calcium entry into mitochondria, and mice deficient in *Micu1* suffer increased mortality and neuromuscular defects owing to mitochondrial calcium accumulation^21^. The *Micu1* gene is composed of 9 exons, and we wondered if the presence of the transgene might affect splicing and/or expression. To address this, we analyzed publicly available bulk RNA-seq data^10^ using the splicing-aware *STAR* aligner^22^ and then evaluated intron retention using *IRFinder*^23^. This revealed greater intron retention specifically at the exon 4/5 junction (**Supplemental Figure 2C**), though the rate of intron retention was low overall, and we also observed lower expression of *Micu1* in *Mx1*-Cre^+/-^ mice (**Supplemental Figure 2D**). Consistent with the function of MICU1 as a gatekeeper for mitochondrial calcium, we found that its reduced expression in *Mx1-Cre^+/-^* mice resulted in significantly greater mitochondrial calcium levels measured by Rhod-2 AM dye staining (**Supplemental Figure 2E**). Finally, we confirmed expression of transcripts from the human *GH1* gene, albeit at low levels (**Supplemental Figure 2F**). Together, these data demonstrate that insertion of the Mx1-Cre transgene is associated with abnormal splicing, reduced *Micu1* expression, and altered mitochondrial calcium homeostasis.

Collectively, these studies demonstrate that widely used transgenic mouse strains can harbor unexpectedly complex genomic structures that remain incompletely defined for decades after their initial development. By combining short and long read sequencing, we resolved the complete insertion sites and structures of the Scl-Cre^ERT^ and Mx1-Cre transgenes. We also show that those two transgenes inserted in close proximity or into mitochondrial genes, disrupting their expression, and impacting mitochondrial function at least for the Mx1-Cre transgene These findings provide practical genotyping tools, clarify the genomic context of both Cre drivers, and illustrate the value of systematic genomic characterization of legacy transgenic models underpinning modern hematopoiesis research.

## Supplemental Data

See accompanying document.

### Acknowledgements

We thank M. Kissner for management of the CSCI Flow Cytometry Core facilities, and all members of the Passegué and Viny laboratories for critical insights and suggestions. J.W.S. was supported by an American Society of Hematology Scholar Award and a Cancer Research Institute (Cinelli Family Foundation) IGNITE award (CRI17278), E.M.S. was supported by T32 Genome and Epigenome Integrity in Cancer training grant (NIH/NCI T32CA26828), and M.A.P. by the NYC Train KUHR training grant (NIH/NIDDK TL1DK136048). This work was funded by an American Society of Hematology Scholar Award and NIH R37CA286857 to A.D.V., NIH R01CA184014 and NIH R35HL135763 to E.P., and was supported in part through the NIH/NCI Cancer Center Support Grant P30CA013696 to CUIMC.

## Author contributions

Conceptualization, J.W.S.; methodology, J.W.S., E.M.S., O.C.O., B.D.W., and M.A.P.; investigation, J.W.S., E.M.S., O.C.O., B.D.W., and M.A.P.; visualization, J.W.S.; funding acquisition, A.D.V. and E.P.; project administration, E.P.; supervision, A.D.V. and E.P.; writing – original draft, J.W.S.; writing – review & editing, J.W.S., E.M.S., A.D.V., and E.P.

