## Supplemental Data for "Genomic insertion sites of the Scl-Cre^ERT^ and Mx1-Cre transgenes disrupt mitochondrial gene expression"

**Supplemental Methods**

**Mice**

All animal experiments were conducted at Columbia University Irving Medical Center (CUIMC) in accordance with approved Institutional Animal Care and Use Committee protocols, and in compliance with all relevant ethical regulations. Scl-Cre^ERT^ (C57BL/6-Tg(Tal1-cre/ERT)42-056Jrg/J) and Mx1-Cre (B6.Cg-Tg(Mx1-cre)1Cgn/J) mice were purchased from the Jackson Laboratory and bred in house. Mice were 8 to 12 weeks of age when used for experiments. No specific randomization or blinding protocol was used with respect to the identity of experimental animals, and both male and female animals were used in all experiments.

**Cell isolation for long read sequencing and bulk RNA-seq**

Bone marrow (BM) cells were obtained by crushing 6 bones (2 femurs, 2 tibias, and 2 pelvises) and spine in flow cytometry buffer (FACS buffer) composed of PBS containing 2% heat-inactivated fetal bovine serum (FBS, Corning MT35016CV). Red blood cells (RBC) were removed by lysis with ACK buffer before enriching BM cells by immunomagnetic separation with the EasySep Mouse Hematopoietic Progenitor Cell Isolation Kit (STEMCELL Technologies 19856). Subsequently, lineage negative enriched BM cells were incubated with Lineage cocktail - BV421 (1:400, BioLegend 133311), Sca-1-PE/Cy7 (1:1000, BioLegend 108114), CD34-FITC (1:75, Invitrogen 11-0341-85), CD16/32-PE (1:200, BioLegend 101307), and c-Kit-APC (1:200, BioLegend 105812) for 30 mins on ice. Stained cells were washed once with FACS buffer and resuspended in FACS buffer containing 1 μg/ml propidium iodide (Invitrogen P3566) for dead cell exclusion. Lin^-^/Sca-1^+^/c-Kit^+^ (LSK) cells and Lin^-^/c-Kit^+^/CD34^+^/CD16/32^+^ granulocyte/macrophage progenitors (GMP) were isolated using a MA900 Multi-Application Cell Sorter (Sony).

**Cell isolation for cellular assays and scRNA-seq**

BM cells were obtained by crushing 8 bones (2 femurs, 2 tibiae, 2 humeri, and 2 pelvic bones) in staining medium composed of Hanks’ buffered saline solution without calcium or magnesium (HBSS, Gibco, 14175079) containing 2% heat-inactivated fetal bovine serum (FBS, Gibco HI FBS, 16140-071). RBCs were removed by ACK lysis and single-cell suspensions of BM cells were purified on a Ficoll gradient (Histopaque 1119, Sigma-Aldrich). BM cells were pre-enriched for c-Kit^+^ cells using c-Kit microbeads (Miltenyi Biotec, 130-091-224) and an AutoMACS cell separator (Miltenyi Biotec). Unfractionated or c-Kit-enriched BM cells were then incubated with CD3e-PE/Cy5 (Invitrogen, 15-0031-63; 1:100), CD4-PE/Cy5 (Invitrogen, 15-0041-81; 1:1600), CD5-PE/Cy5 (BioLegend, 100610; 1:800), CD8a-PE/Cy5 (Invitrogen, 15-0081-81; 1:800), CD11b-PE/Cy5 (Invitrogen, 15-0112-81;1:1600), CD19-PE/Cy5 (BioLegend, 115510; 1:400), B220-PE/Cy5 (Invitrogen, 15-0452-81; 1:800), Gr1-PE/Cy5 (Invitrogen, 15-5931-82, 1:800), Ter119-PE/Cy5 (Invitrogen, 15-5921-83; 1:400), c-Kit-APC/Cy7 (BioLegend, 105826; 1:800); Sca-1-BV421 (BioLegend, 108128; 1:400); CD150-BV650 (BioLegend, 115931; 1:200); CD48-AF700 (BioLegend, 103426; 1:400); Flt3-PE (Invitrogen, 12-1351-82; 1:100), CD34-FITC (Invitrogen, 11-0341-85; 1:50), and CD16/32-PE/Cy7 (BioLegend, 101317; 1:800) for 30 mins on ice. Stained cells were washed once with staining media and either resuspended in staining media containing 1 μg/ml propidium iodide (Sigma P4170) for cell isolation or further stained for cellular assays. LK, LSK and Lin^-^/Sca-1^+^/c-Kit^+^/Flk2^-^/CD48^-^/CD150^+^ hematopoietic stem cells (HSC) were isolated on a FACS Aria II SORP (BD) cell sorter using double sorting for purity.

**Short read whole genome sequencing**

Data for short read whole genome sequencing of wild type, *Scl-Cre^+/-^*, and *Mx1-Cre^+/-^* mice were retrieved from the National Center for Biotechnology Information (NCBI) BioProject PRJNA909339^[10]^. Fastq files were aligned to the mm10 genome using *minibwa* (v.0.7)^11^, before sorting and indexing with *samtools* (v.1.24)^24^. Fastq files for Mx1-Cre and wild type mice were additionally aligned to the human hg38 genome, whereas samples from Scl-Cre^ERT^ and wild type mice were aligned to the genome of *Streptococcus oralis* strain Shonai-03 (NCBI genome assembly ASM5973810v1). Aligned bam files were visualized using the Integrative Genomics Viewer (IGV, v.2.19.8)^25^, and plots of sequencing coverage were generated with the function *plotKaryotype* in the R package *karyoploteR* (v.1.8.4)^26^. Copy number variants were estimated with *CNVpytor* (v.1.3.2)^27^.

**Structural variant calling**

To call structural variants involving the Cre transgenes, we created estimated sequences for each transgene contig. First, we extracted endogenous sequences with increased coverage directly from IGV, including enhancer and promoter regions of *Tal1*, the promoter region of *Mx1*, and the human *GH1* gene. Next, we obtained generic Cre (accession NC_005856.1) and Cre^ERT^ (accession KR632635.1) sequences from GenBank. Finally, we performed *de novo* assembly of junction regions by manually extracting the sequence of candidate reads from IGV that had soft-clipped regions spanning different portions of the transgene. We used these reads as seeds for *de novo* assembly with *Kollector* (v.1.0.1)^28^, with settings -j 1, -k 64, -K 25, -r 0.7, -s 0.5, and -n 10000. We aligned sequences for each transgene using *MAFFT* (v.7.526)^29^ and then created a consensus contig by majority call at each base pair, where the sequence was represented by multiple overlapping sections. We added these contigs to the mouse mm10 genome and masked endogenous regions shared with the transgene plus a 200 bp buffer (i.e. *Tal1* promoter and enhancer and *Esr1* gene in Scl-Cre^ERT^; *Mx1* promoter in Mx1-Cre) using *maskfasta* in *bedtools* (v.2.31.0)^30^. We then repeated genome alignment of short read whole genome sequencing fastq files to this new reference before performing structural variant calling in the aligned bam files using *DELLY* (v.2.7.0)^12^. Variants of type BND (i.e., breakends) involving the transgenes were plotted in *R* (v.4.5.2) using the package *circlize* (v.1)^31^.

**Long read whole genome sequencing**

A total of 300,000 LSK cells were isolated by flow cytometry from wild-type, *Scl-Cre^ERT+/-^*, and *Mx1-Cre^+/-^* mice. Nuclei were isolated using the Nuclei EZ Prep kit (Sigma-Aldrich NUC101), and high-molecular-weight genomic DNA was extracted using the GenFind V3 DNA Extraction kit (Beckman Coulter C34880), following the manufacturer’s instructions. Extracted genomic DNA was sheared to an average fragment size of approximately 10–15 kbp using g-TUBEs (Covaris 520079) to balance read length and sequencing throughput. DNA quantity and integrity were evaluated with Qubit dsDNA HS assay kit (ThermoFisher Scientific) and TapeStation D5000 DNA ScreenTape analysis (Agilent). At least 200 ng of sheared genomic DNA was used for library preparation with the Ligation Sequencing Kit V14 (Oxford Nanopore Technologies SQK-LSK114), according to the manufacturer’s instructions. Prepared libraries were sequenced for up to 72 hours on the PromethION 2 Solo platform (Oxford Nanopore Technologies). Raw Oxford Nanopore sequencing data in POD5 format were basecalled using *Dorado* (v5.2.0, Oxford Nanopore Technologies) with the high accuracy basecalling model. Basecalled reads were aligned to the mouse mm10 genome using *minimap2* (v2.31)^13^ and aligned bam files were processed using *samtools*.

***De novo* assembly of transgene sequences**

To derive the sequence of the transgenes, long reads were manually selected from IGV if they overlapped one of the endogenous sequence regions and had long soft-clipped sequences. For Mx1-Cre samples, these reads were assembled directly using *LongReadWalker* (v.0.1), with settings --block 3000, --simcut 90, and --lencut 500. For Scl-Cre^ERT^, the long region of bacterial DNA initially prevented the same approach, and we therefore created a mm10 reference with a contig that was progressively extended through repeated rounds of genome alignment as the bacterial DNA was identified. Once this region was covered, sequences were assembled using *LongReadWalker* with the same settings.

**Flow cytometry cellular assays**

For evaluation of mitochondrial membrane potential, 10^7^ BM cells were initially stained for surface markers then incubated with tetramethylrhoadmine ethyl ester perchlorate (TMRE, Enzo Life Sciences enz-52309) at a final concentration of 40 nM in HBSS for 30 mins at 37^o^C, washed once with staining medium, and finally resuspended in PI-containing staining medium before acquisition. For evaluation of mitochondrial calcium concentration, 10^6^ c-Kit-enriched BM cells were incubated for 1 hour at 37^o^C in Iscove’s modified Dulbecco medium (IMDM, Invitrogen 31-980-097) containing 5% FBS, 100 U/ml penicillin and 100 μg/ml streptomycin (Thermo Scientific 15140122), 0.1 mM non-essential amino acids (Fisher Scientific 11-140-050), 1 mM sodium pyruvate (Fisher Scientific 11-360-070), 2 mM L-glutamine (Fisher Scientific 35-050-061), 50 μM 2-mercaptoethanol (Sigma M7522), and the following cytokines (all from PeproTech): IL3 (10 ng/ml), granulocyte–macrophage colony-stimulating factor (GM-CSF; 10 ng/ml), stem cell factor (SCF; 25 ng/ml), IL-11 (25 ng/ml), Flt3L (25 ng/ml), thrombopoietin (TPO; 25 ng/ml), and erythropoietin (EPO; 4 U/ml). After this, cells were washed twice with PBS then incubated with Rhod-2 AM (MedChem Express HY-D0989) at 5 μM in PBS for 30 mins on ice. Cells were then washed with PBS before acquisition. Flow cytometric analyses were performed on a NovoCyte Quanteon or NovoCyte Penteon cell analyzer (Agilent). Data collection was performed using FACSDiva (v.9) or NovoExpress (v.1.6.2), and analysis was conducted using FlowJo (v.9/v.10).

**Seahorse assays**

Oxygen consumption rates (OCR) and extracellular acidification rates (ECAR) were measured using an 8-well Seahorse XF HS Mini Analyzer according to the manufacturer’s instructions (Agilent). In brief, 50,000 LK cells were sorted into 1.5 ml tubes, rested on ice for 1 hour, and centrifuged at 400 *g* for 5 min. Supernatant was aspirated to 20 μl and cells were resuspended with 180 μl of XF base medium (Agilent 103576-100) containing 10 mM glucose, 2 mM L-glutamine, 0.075% 1N NaOH, and the following cytokines (all from PeproTech): IL-3 (10 ng/ml), granulocyte–macrophage colony-stimulating factor (GM-CSF; 10 ng/ml), stem cell factor (SCF; 25 ng/ml), IL-11 (25 ng/ml), Flt3L (25 ng/ml), thrombopoietin (TPO; 25 ng/ml), and erythropoietin (EPO; 4 U/ml). Cells were transferred into XF HS PDL Miniplates and left to equilibrate for 1 hour at 37°C in a non-CO_2_ incubator. For mitochondrial stress tests, 10X injection dilutions were prepared for oligomycin A (final 5 μM, Sigma-Aldrich 75351), FCCP (final 2 μM, Sigma-Aldrich C2920), and rotenone/antimycin A (final 1 μM/1 μM; Sigma-Aldrich R8875/A8674).

**Western blots**

For protein extraction, 10^7^ BM cells were centrifuged at 350 *g* for 5 minutes at 4^o^C then resuspended in 100 μl of lysis buffer made from: 10 ml of Pierce RIPA lysis buffer (ThermoFisher Scientific 89901), 1 PhosSTOP phosphatase inhibitor tablet (Roche 04906845001), and 1 cOmplete Mini EDTA Protease inhibitor tablet (Roche 11836170001). After incubating in lysis buffer for 30 minutes on ice, the lysed cells were centrifuged at 15,000 *g* for 15 minutes at 4^o^C, and the supernatant was collected. Protein concentration was calculated using a Pierce BCA Protein Assay Kit (ThermoFisher Scientific 23227), and samples were diluted to a final concentration of 1 μg/μl using lysis buffer containing 10x Sample Reducing Agent (ThermoFisher Scientific NP0009) and 4x NuPAGE LDS Sample Buffer (Fisher Scientific NP0008). Per sample, 30 μg of protein was loaded onto a 4-12% NuPAGE Bis-Tris mini protein gel (ThermoFisher Scientific NP0335BOX) and run at 120 V for 2 hours. After running, the gel was bound to an Immuno-Blot PVDF Membrane (Bio-Rad 1620177) activated by methanol and sandwiched between 2 Blot Absorbent Filter Papers (Bio-Rad 1620118), 2 sponges, and a wet transfer cassette. A wet transfer was then performed at 90 V for 150 minutes at 4^o^C. After transfer, protein presence was briefly confirmed by staining the membrane with Ponceau stain (Sigma-Aldrich P7170-1L). The ponceau was then washed with 1x TBS-T. For blocking, the membrane was submerged in 3% nonfat milk in TBS-T for 1 hour at room temperature while on a shaker. For primary staining, the membrane was stained with rabbit anti-mouse ECHDC2 antibody (Invitrogen PA5-89924) and rabbit anti-mouse vinculin (Cell Signaling Technology 13901), all at 1:1000 dilution overnight at 4^o^C. Secondary staining was performed with goat anti-rabbit antibody conjugated to horseradish peroxidase (Cell Signaling Technology 7074P2) at 1:5,000 dilution for 1 hour at room temperature. After staining, Prosignal Pico ECL Reagent (Genesee Scientific 20-300) was concentrated onto the membrane for 1 minute before imaging on an iBright 1500 imager (Invitrogen). Band intensity relative to vinculin was quantified using ImageJ software.

**Single-cell RNA sequencing**

Data for *Scl-Cre^ERT+/-^:Myc^f/+^* and *Scl-Cre^ERT+/-^:Gls^f/f^* samples were downloaded from GEO under accession GSE318312. For new samples, between 30,000 to 50,000 LK or LSK cells were sorted into 1.5 ml tubes containing a 1:1 mixture of HBSS and FBS and then rested for 1 hour on ice before pelleting at 350 x *g* for 5 minutes at 4°C. The supernatant was removed after centrifugation down to a volume of 40 μl before gel bead-in-emulsion (GEM) generation and 3' RNA library preparation were performed according to 10X Genomics protocols CG000315 Rev E and CG000731, targeting 5000 cell data recovery. RNA libraries were pooled 1:1:1:etc., sequenced on an Illumina NovaSeq 6000 (2x150 bp, 2.5 billion reads), and aligned using Cell Ranger count (v.9.0) to mouse genome mm10. Cell Ranger output files were loaded into *Seurat* (v.5)^32^ in *R* (v.4.5.2). Cells were retained for analysis if they passed the following quality control filters: unique genes per cell >200 and <9000, total RNA counts per cell >2000 and <60,000, and mitochondrial genes <7% of total RNA counts per cell. Data were normalized using *SCTransform* in Seurat, then different samples were integrated using *IntegrateLayers* and options method = CCAIntegration and normalization.method = “SCT”. Nearest neighbors were identified using *FindNeighbors*, using reduction = “integrated.dr”. Differentially expressed genes were evaluated using the *FindMarkers* function in *Seurat*, with options min.pct = 0.25 and logfc.threshold = 0.25.

**Bulk RNA sequencing**

Approximately 200,000 GMP cells were sorted into 5 ml tubes containing FACS buffer, washed once with FACS buffer, and resuspended in 100 µl of RNA Lysis Buffer before RNA extraction (Quick-RNA Microprep Kit, Zymo Research R1050). RNA-seq libraries were prepared from the extracted RNA using the SMART-Seq mRNA LP Kit (Takara 634768). Libraries were sequenced on an Illumina NovaSeq X platform to a target depth of approximately 30 million reads per sample. For Mx1-Cre^+/-^ samples, raw sequencing data were obtained from GEO, accession GSE138006 and reanalyzed for this study. Fastq files were processed using the nf-core/rnaseq pipeline (v.3.24.0) with Nextflow (v.24.10.0.5928) and default pipeline settings^33^. Reads were aligned to the mm10 genome, and gene-level quantification was performed using *Salmon* (v.2.8.0)^34^. Differential gene expression analysis was conducted using *DESeq2* (v.1.46.0)^35^. Genes were considered differentially expressed if they met a false discovery rate (FDR) threshold of less than 0.05 and an absolute log₂ fold-change threshold of 1.

**Splicing analysis**

Fastq files for bulk RNA sequencing of *Mx1-Cre^-/-^* and *Mx1-Cre^+/-^* BM were downloaded from GEO, accession GSE212222, and aligned to the mouse mm10 genome using *STAR* (v.2.7.11b)^22^. Intron retention was then evaluated using *IRFinder* (v.2.0.1)^23^, using the pre-built *STAR* reference. Sashimi plots were generated with *ggsashimi* (v.1.1.5)^36^.

**Single-cell ATAC sequencing**

For scATAC-seq, 50,000 LSK cells were sorted into 1.5 ml tubes containing 500 μl of HBSS with 2% FBS and allowed to rest on ice for 1 hour prior to centrifugation. Cells were pelleted at 350 *g* for 5 minutes at 4°C and resuspended in 0.04% BSA in PBS and pelleted again at 350 *g* for 5 minutes at 4°C. Supernatant was removed, and the pelleted cells were lysed by adding 45 μl of chilled lysis buffer (10mM Tris-HCl [pH 7.4], 10mM NaCl, 3mM MgCl_2_, 0.1% Tween-20, 0.1% NP-40 Substitute, 0.01% Digitonin, 1% BSA, 1mM DTT, 1U/μL RNase inhibitor) and pipetted gently 3 times before incubating on ice for 3 minutes. Resulting nuclei were washed by adding 50 μl of chilled wash buffer (10mM Tris-HCl [pH 7.4], 10mM NaCl, 3mM MgCl_2_, 0.1% Tween-20, 1% BSA, 1mM DTT, 1U/μL RNase inhibitor). Nuclei were pelleted at 500 *g* for 10 minutes at 4°C and were washed in diluted nuclei buffer (10X Genomics). scATAC-seq GEM generation and library preparation was performed according to 10X Genomics protocol CG000496 Rev B, targeting 5000 cell data recovery. ATAC libraries were pooled 1:1:1:etc, sequenced on an Illumina NovaSeq 5000, and alignment was performed using Cell Ranger ATAC (v.2.1.0) to mouse genome mm10. The output of Cell Ranger ATAC was loaded into *R* using *Signac* (v.1.17.1)^37^. Cells were retained if they passed the following quality control filters: peak region fragments per cell >3000 and <50,000, percentage of reads in peaks >15%, blacklist ratio <0.05, nucleosome signal <4, and transcription start site enrichment >2. A combined peak set was made for all samples in the experiment and reads mapping to peaks were then counted using the *FeatureMatrix* function. Samples were integrated according to the *Signac* integration vignette, using *FindIntegrationAnchors* with reduction = “lsi” and using the peaks from a merged object containing all samples. The samples were then integrated with *IntegrateEmbeddings*, using the “lsi” reduction of the merged object in dimensions 1-30. A coverage plot for the Scl-Cre^ERT^ transgene region was created with the function *CoveragePlot*.

**qRT-PCR**

Samples of 50,000 BM cells were centrifuged and resuspended in RLT plus buffer (QIAGEN 1053393) with 1% 2-mercaptoethanol (Fisher Scientific 21-985-023) before RNA was extracted using the RNeasy Plus Micro Kit (QIAGEN 74034) according to the manufacturer’s instructions. Complementary DNA was synthesized using the High-Capacity cDNA Reverse Transcription kit (ThermoFisher Scientific 4374967) according to the manufacturer’s instructions. qRT-PCR reactions were performed in duplicate for each target gene using Ssofast EvaGreen qPCR Supermix with Low ROX (contains SYBR green, Bio-Rad 1725211) in a final reaction volume of 10 μl in 384 well plates. The following primers were used: *Echdc2* full length (forward CGCAATGCCTTGGGGAATG, reverse TTCACCGCACTTCTGAAGAGC), *Echdc2* transcript variant (forward GACCTCCGAATAGCAGCTTCT, reverse CACGGCATGATTTACCAGGC), *Micu1* (forward ACACCCTCAAGTCTGGCTTAT, reverse TTCCCATCTTTGAAGTGCTTCTT), human *GH1* (forward CAGGGAGGAAACACAACAGAAA, reverse TTAGGAGGTCATAGACGTTGCT). Data were acquired in a CFX Opus 384 thermocycler (Bio-Rad), with the following reaction conditions: step 1: 95^o^C for 30 seconds, step 2: 95^o^C for 5 seconds, 60^o^C for 30 seconds for 40 cycles, followed by melt curve. Expression of genes of interest was normalized to expression of β-actin (*Actb*) using the formula:

$$relative expression =2^{-(Cq target - Cq Actb)}$$

**PCR genotyping**

The following primers were designed based on the sequence of the transgene insertions: A (Chr4 5’ flank forward, AGGAGCGGTTGTAACTAGAAAGCTTG), B (Chr4 deleted region reverse, AGTAGATGTGAATTAGACCACACGCT), C (Scl-Cre^ERT^ Cre fragment reverse, CAGAGACGGAAATCCATCGCTC), D (Chr10 5’ flank forward, CAGACCTACCATTAGCATTATAAATCTC), E (Chr10 deleted region reverse, CAGGATACCTTAGGTCAAAAACCAAC), and F (Mx1-Cre Mx1 reverse, CTCAGCAAGTAAAGACATTTGC). Combinations of these primers can be used to distinguish mice that have wild type sequence at Chr4 (A+B), possess the Scl-Cre^ERT^ transgene (A+C), have wild type sequence at Chr10 (D+E), or have the Mx1-Cre transgene (D+F). In addition, we used generic Cre genotyping primers as positive controls: forward GGACATGTTCAGGGATCGCCAGGCG, reverse GCATAACCAGTGAAACAGCATTGCTG. We performed PCR reactions using these combinations of primers each at 10 μM with 0.2 mM dNTPs, 5% acetamide, and 1X reaction buffer containing KCl, tricine, and MgCl_2_ in a final volume of 25 μl. The reaction conditions were step 1: 94^o^C for 2 minutes; step 2: 94^o^C for 30 seconds, 60^o^C for 45 seconds, 72^o^C for 1 minute for 35 cycles; and step 3: 72^o^C for 5 minutes. PCR products were run on 2% agarose gels containing GelRed Nucleic Acid Stain (1:15,000, Biotium 41002) and images were acquired with a Molecular Imager Gel Doc XR+ (Bio-Rad) with Image Lab Software (v.6.0.1, Bio-Rad).

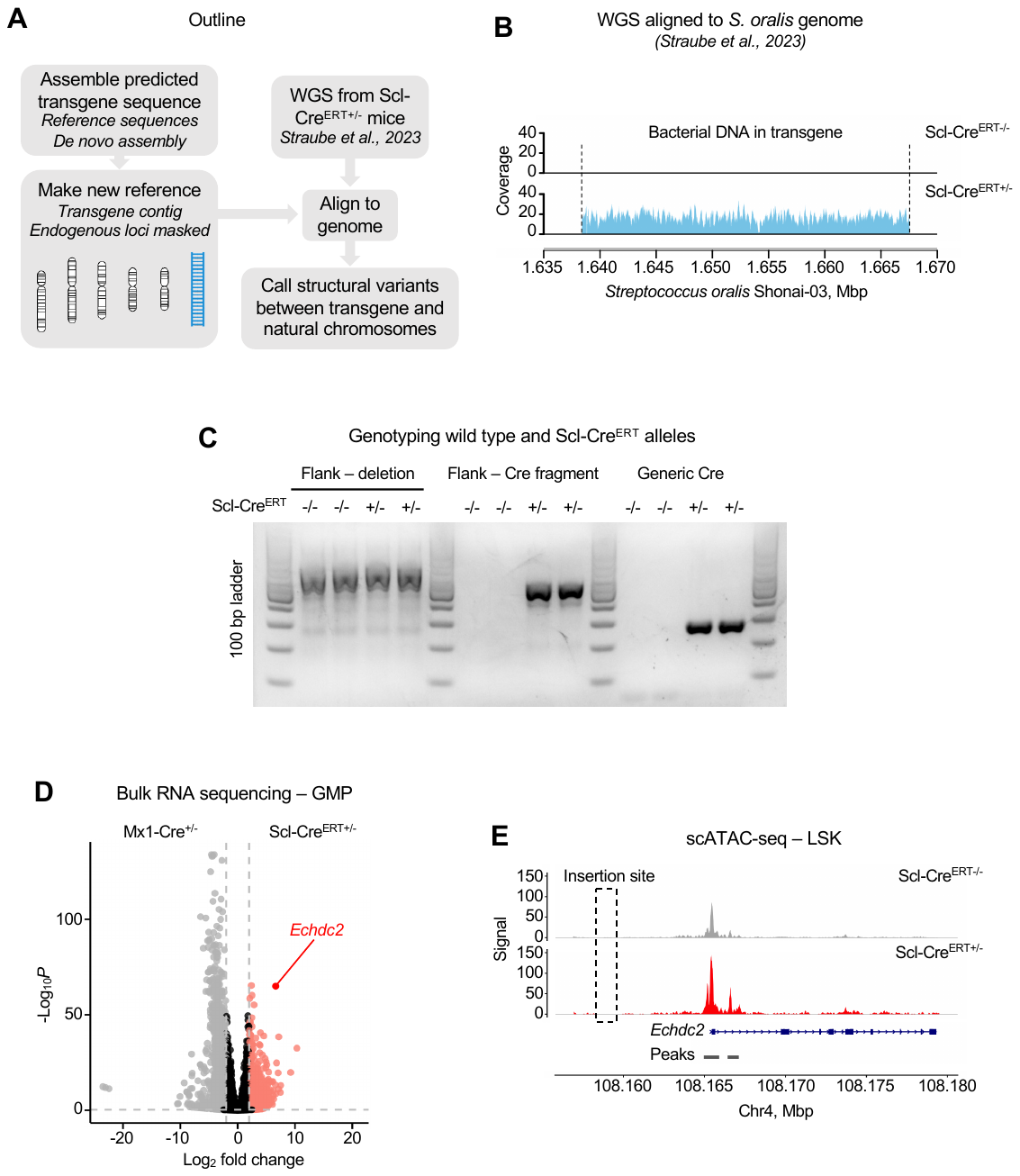

**Supplemental Figure 1. Combining short and long read whole genome sequencing for transgene discovery. A,** Outline showing workflow for analysis of published short read whole genome sequencing (WGS) data. **B,** Coverage plot for short read WGS data aligned to the genome of the bacterium *Streptococcus oralis*. Mbp: million base pairs. **C,** Image of agarose gel showing PCR products for sets of primers designed to amplify the wild type Chr4 allele (flank – deletion) and the genome-specific location of the Scl-Cre^ERT^ transgene (flank – Cre fragment), along with existing generic Cre primers currently used for genotyping. **D,** Volcano plot showing differentially expressed genes in granulocyte macrophage progenitors (GMP) of indicated genotypes. *P. values* from Wilcoxon rank sum tests. **E,** Coverage plot from single-cell ATAC sequencing (scATAC-seq) data showing accessibility at Scl-Cre^ERT^ insertion site.

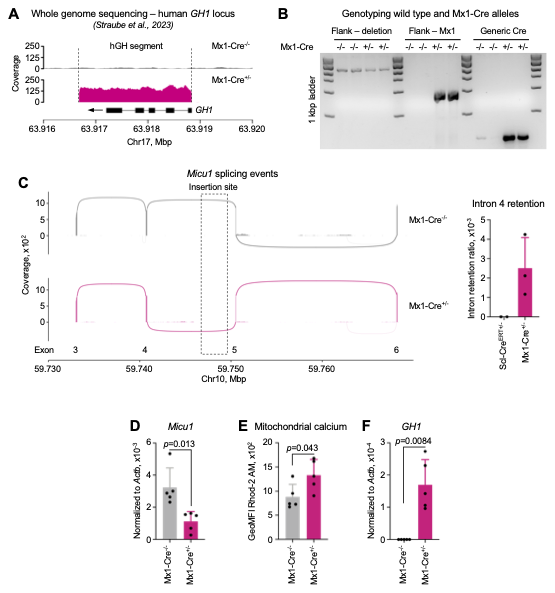

**Supplemental Figure 2. Mx1-Cre transgene affects expression of *Micu1*. A,** Coverage plot for short read whole genome sequencing aligned to the human hg38 genome. **B,** Image of agarose gel showing PCR products for sets of primers designed to amplify the wild type Chr10 allele (flank – deletion) and the genome-specific location of the Mx1-Cre transgene (flank – Mx1), along with existing generic Cre primers currently used for genotyping. **C,** Sashimi plot (left) showing predicted exon junctions along with RNA read coverage, and quantification of intron retention (right) between exons 4 and 5 in indicated genotypes. Points represent individual mice with mean ± S.D. **D,** Expression of *Micu1* gene by qRT-PCR, normalized to *Actb*. Points represent individual mice with mean ± S.D. *P. value* from Welch’s t test. **E,** Quantification of mitochondrial calcium concentration in c-Kit enriched cells by Rhod-2 AM staining. Points represent individual mice with mean ± S.D. *P. value* from Welch’s t test. **F,** Expression of human *GH1* gene by qRT-PCR, normalized to *Actb*. Points represent individual mice with mean ± S.D. *P. value* from Welch’s t test.
